# FIRE Plotting Studio links experimental design and statistical results to inspectable scientific figures

**DOI:** 10.64898/2026.12.11.773400

**Authors:** David R. Maestas, Tracey Moyston, Jacqueline L. Avila, Casey Cargill, Leon X. Min, Alexander Park, Jonathan P. Vande Geest

## Abstract

Scientific figures are central to the communication and evaluation of experimental findings, yet the information necessary to interpret them can become dispersed across research workflows. Here, we present FIRE Plotting Studio, a scientific analysis and visualization application developed in MATLAB and Python that integrates experimental design documentation, statistical analysis, interactive figure preparation, and project organization. FIRE preserves the relationships among experimental observations, completed analyses, and individual figure revisions throughout the development of a study. Standalone recreation scripts enable graphical reconstruction in MATLAB, Python, and R, while interactive Figure Inspection Packages provide offline access to panel-specific experimental declarations, analytical results, and supporting data. We demonstrate the preservation of analytical results during figure revision and the identification of shared and distinct specimens across figure panels. Through these capabilities, FIRE provides a framework for incorporating scientific transparency into everyday research workflows and extending access to the evidence supporting scientific figures.

## Introduction

In biomedical research, scientific figures are central to the communication, interpretation, and evaluation of experimental findings. Beyond summarizing results, they reflect decisions concerning experimental design, data inclusion, independent replication, statistical inference, and the representation of uncertainty. However, many of these decisions cannot be recovered from the figure alone. Repeated measurements from a single experimental unit, for example, do not constitute additional independent experimental units, and failure to distinguish among biological, experimental, and observational units can compromise statistical inference^1^. Similarly, conventional graphical representations can obscure important characteristics of the underlying data, including the distribution of observations and relationships between paired measurements^2^. While conventions have been established for authors to describe these details in the figure legends and methods sections of manuscripts, incomplete reporting remains a common problem that can make it difficult to evaluate or reproduce the work, even within the laboratory that produced the study^3,4^.

The separation of a scientific figure from its supporting information is, in part, a consequence of how biomedical research is conducted. Data collection, curation, statistical analysis, plotting, figure assembly, and manuscript preparation often take place across several different software applications (**Fig. 1a**). As datasets, analytical methods, and graphical presentations are revised throughout the development of a study, multiple versions of the same result may coexist. Although the original data and analytical records may still exist, identifying which of these records corresponds to a particular figure panel can become increasingly difficult. While this poses obvious challenges for peer reviewers and readers of a manuscript, a more fundamental problem exists within the research laboratory itself. A laboratory member attempting to reproduce a previously reported result, or even merely regenerate a figure panel, may be unable to locate all of the information necessary to do so. Similarly, a principal investigator evaluating whether the data support a proposed conclusion may need to determine which specimens were included in an analysis, how experimental replicates were defined, or which statistical comparisons were performed. Although researchers, principal investigators, peer reviewers, and readers engage with scientific figures for different purposes, they each depend upon access to much of the same underlying information (**Fig. 1b**).

**Figure 1.**
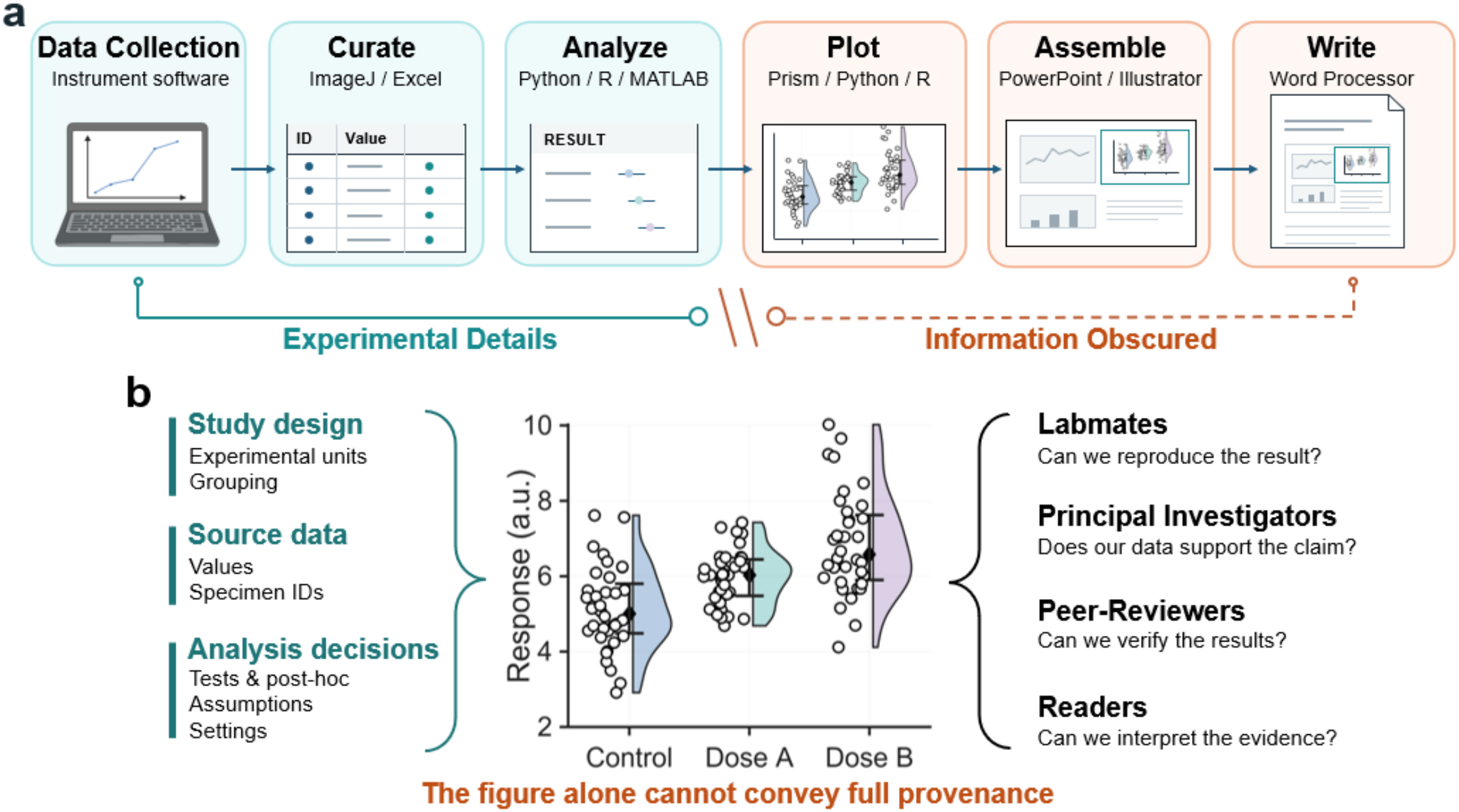
Scientific figures need an inspectable record of how they were produced. **a.** A typical workflow passes experimental information through data collection, curation, analysis, plotting, panel assembly and manuscript writing. As results move into publication graphics, the records that explain their origin can become disconnected from the image. **b.** Interpretation connects a visible plot to the study design, source values and identifiers, and analysis decisions. These records support the complementary questions asked by authors, reviewers and readers.

The consequences of incomplete experimental and statistical reporting have been well documented in the context of the reproducibility crisis in modern science. In a survey of 200 published animal studies involving parental interventions and measurements in offspring, Lazic and colleagues identified pseudoreplication in 46% of studies, while an additional 32% provided insufficient information to determine whether experimental replication was appropriate¹. In a separate review of preclinical research across 16 journals, Gosselin identified substantial deficiencies in statistical reporting, with median proportions of 44.8%, 31.0%, and 44.2% of articles across journals providing insufficient descriptions of statistical tests, software, and sample sizes, respectively³. More broadly, the Reproducibility Project: Cancer Biology encountered considerable difficulties reconstructing published experimental methods. None of the 193 experiments initially selected for replication was described in sufficient detail to develop a complete replication protocol without additional clarification, and publicly accessible information sufficient for effect-size calculations and power analyses was available for only four experiments⁴. These findings highlight the importance of providing not only the experimental outcomes but also sufficient information to understand how those outcomes were obtained.

Considerable efforts have been made to address these challenges through the establishment of reporting guidelines and recommendations for reproducible research. The ARRIVE 2.0 guidelines and the Materials Design Analysis Reporting (MDAR) framework, for example, provide investigators with guidance on the information necessary for transparent reporting of experimental design, research materials, and analytical methods^5,6^. Similarly, recommendations for reproducible computational research emphasize the preservation of data, analytical procedures, parameters, and software environments^7,8^. However, the responsibility for documenting, organizing, and communicating this information remains largely with the individual researcher. When these efforts occur retrospectively, such as during manuscript preparation or in response to inquiries from peer reviewers, researchers must often reconstruct decisions made considerably earlier in the study. Accordingly, there is an opportunity to facilitate more transparent reporting by incorporating the documentation and preservation of this information into the same workflows that researchers use to analyze their data and prepare scientific figures.

Several software applications have been developed to improve the accessibility, versatility, and reproducibility of scientific data analysis and visualization. The MATLAB toolbox gramm provides a declarative approach to statistical graphics, while Instant Clue integrates interactive data analysis and visualization^9,10^. More recently, MakeMyFigure has combined statistical analysis and quantitative figure preparation with machine-readable specifications that enable individual figure panels to be regenerated^11^. Other applications, such as PyFigures, ENCORE, and Vitessce, have advanced reproducible figure assembly and quality control, the organization and dissemination of computational research, and interactive exploration of complex biological datasets, respectively^12–14^. Collectively, these developments demonstrate the potential for research software to extend beyond the generation of scientific figures and facilitate how experimental findings are documented, communicated, and subsequently examined by others. Of particular interest in the present work was how these principles could be incorporated into the everyday analytical and figure preparation workflows of biomedical researchers, with an emphasis on preserving the relationships among experimental design, statistical analysis, and graphical presentation, and making this information accessible to those evaluating manuscript figure panels.

The purpose of this work is to present FIRE Plotting Studio, a scientific analysis and visualization application initially developed in MATLAB, an established computational environment in biomedical engineering that integrates numerical computing, statistical analysis, and scientific visualization^15^. To broaden its accessibility to the scientific community, we subsequently developed a complementary Python implementation. FIRE integrates experimental design documentation, statistical analysis, interactive figure preparation, and project organization within a common research environment. Researchers can define experimental units and relationships among observations, document data inclusion and exclusion, examine statistical recommendations, and generate a broad range of scientific plots without the need to develop custom scripts. By retaining datasets, completed analyses, and graphical presentations as distinct but interconnected records within a research project, FIRE allows researchers to develop and revise scientific figures while preserving their link to the original analytical results.

To extend these capabilities beyond the application itself, we developed export mechanisms through which researchers can independently recreate saved plots in MATLAB, Python, and R, as well as generate interactive Figure Inspection Packages that can be accessed offline. When shared, these packages allow lab members, principal investigators, collaborators, peer reviewers, and readers to examine the experimental declarations, observations, statistical methods, and analytical results associated with individual manuscript figure panels without requiring access to FIRE or its original software environment. Through these integrated capabilities, we sought to reduce the burden associated with documenting and communicating experimental and analytical information, while enabling scientific figures to serve not only as representations of experimental findings but also as points of access to the evidence supporting them.

## Results

### Connecting experimental information with scientific figures

To address the separation of experimental and analytical information from scientific figures, we developed FIRE Plotting Studio to incorporate the documentation and preservation of this information into the data analysis and figure preparation process. The application provides a common environment in which researchers can import experimental data, describe the experimental structure, perform statistical analyses, prepare graphical representations of their findings, and organize these materials within a research project. By establishing connections among these activities, FIRE preserves information that can otherwise become dispersed across multiple software applications during the development of a scientific figure (**Fig. 1**).

Researchers can import data from commonly used file formats, including CSV and Excel, or enter data directly through the application. To facilitate the incorporation of existing research materials, we additionally implemented the ability to import data from GraphPad Prism files. Within the MATLAB Project workflow, users can examine the original Prism data table, assign the imported variables, and retain information concerning the original location and exclusion status of individual observations. Consequently, an observation excluded from a statistical analysis can remain associated with the original dataset, allowing researchers to subsequently identify which measurements were included or excluded when generating a particular result.

Of particular importance to the interpretation of biomedical data is the distinction between the number of observations collected and the number of independent experimental units from which those observations were obtained. FIRE allows researchers to identify the experimental unit, describe the relationships among observations, and document how measurements are grouped and prepared for analysis. For paired experiments, for example, the application uses experimental-unit identifiers to match observations across conditions and identify incomplete pairs. This information remains associated with the corresponding analysis and graphical presentation, allowing researchers to distinguish the original measurements, the observations included in the analysis, and the quantities represented in the figure. Researchers can also generate descriptive graphical representations of their data without performing an inferential statistical analysis.

Although this information is initially documented to facilitate the work of the investigator, its preservation serves several additional purposes throughout the development and dissemination of a study. Laboratory members can revisit earlier analyses, principal investigators can examine the experimental basis of a reported finding, and peer reviewers and readers can access information associated with individual manuscript figure panels. We therefore designed the application not only to facilitate the generation of scientific figures but also to preserve the information necessary for their subsequent interpretation and evaluation.

### Integrated workflows for experimental design, statistical analysis, and scientific visualization

To accommodate the diversity of experimental data encountered in biomedical research, we developed a series of dedicated analytical and visualization modules within FIRE Plotting Studio (**Fig. 2a**). These include workflows for experimental design, group comparisons, gene expression, time-to-event analysis, curve fitting, correlation and regression, distribution analysis, and three-dimensional visualization. Each module incorporates analytical methods and graphical representations relevant to its respective data structure, while maintaining a common approach to data preparation, analysis, figure customization, and export (**Fig. 2b-i**).

**Figure 2.**
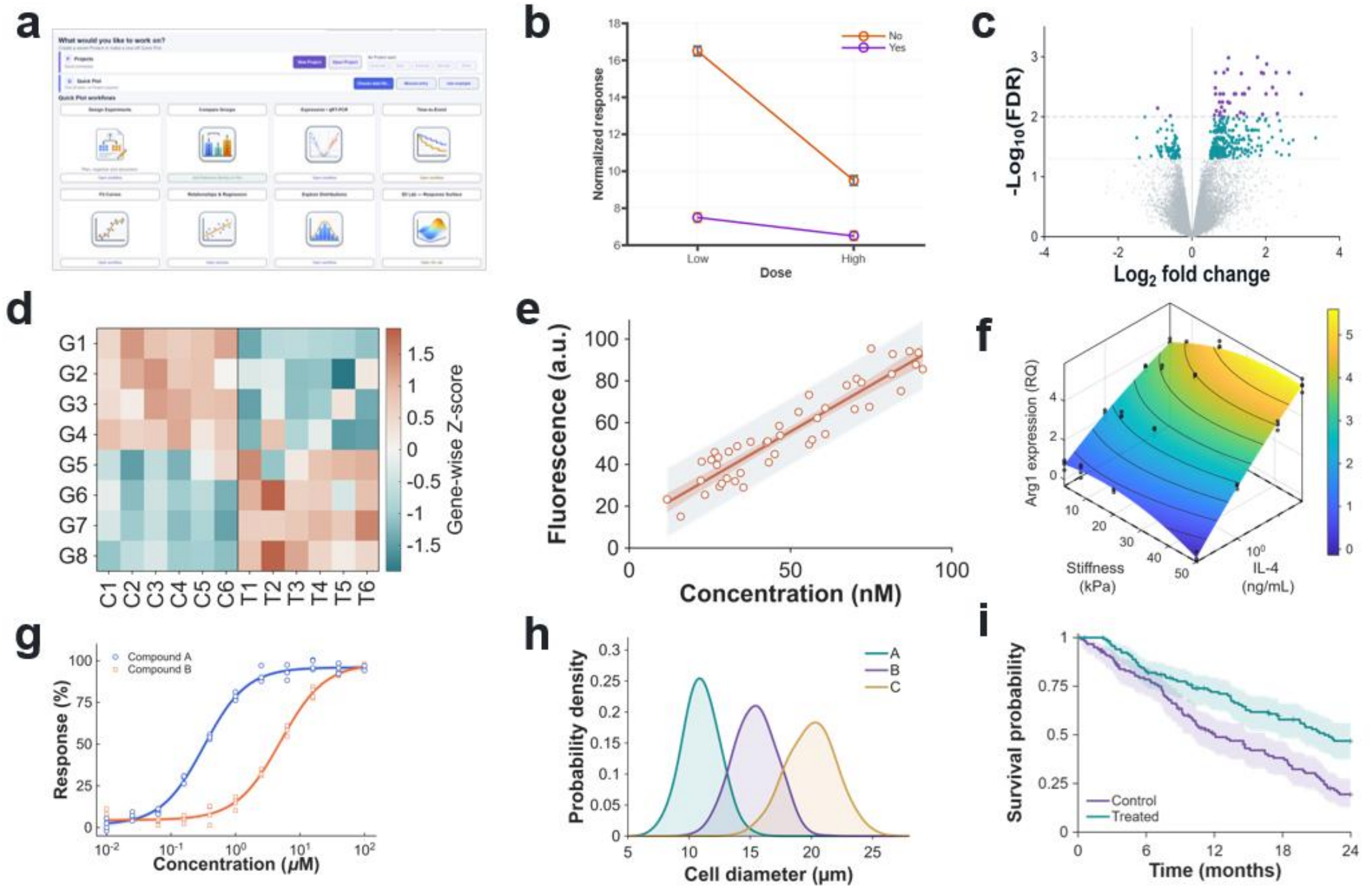
FIRE Plotting Studio supports diverse scientific data and plot families. **a.** The application provides Quick Plot and Project Mode entry routes and dedicated workflows for experimental design, statistical analysis, and scientific visualization. **b-i.** Representative outputs include an interaction plot showing estimated mean responses at low and high doses with and without treatment from a two-way ANOVA (**b**), expression changes in a volcano plot (**c**), multivariate expression profiles in a heatmap (**d**), regression analysis (**e**), a three-dimensional response surface (**f**), fitted dose–response curves (**g**), probability density distributions (**h**), and Kaplan-Meier survival curves (**i**). All use synthetic data.

The Design Experiments module, implemented through DesignLab, provides researchers with an environment in which to describe the structure of an experiment and examine its analytical requirements. Users identify experimental units, assign response variables, define experimental factors, and specify relationships among measurements. For experiments involving repeated measurements, the application examines the consistency of factor assignments within individual experimental units and identifies conditions that require further clarification or preparation before analysis. Dedicated workflows accommodate paired, factorial, and longitudinal experimental designs. In addition, when researchers aggregate technical replicates, the application preserves their association with the original observations, allowing the number of collected measurements to remain distinguishable from the number of independent experimental units contributing to statistical inference.

The Compare Groups module provides a more direct workflow for analyzing independent experimental groups. Researchers can examine statistical recommendations, select analytical methods and post-hoc comparisons, review the resulting statistical outputs, and generate graphical representations of the findings. The application documents the statistical method performed, the comparisons conducted, and any adjustment for multiple comparisons, together with the corresponding estimates and measures of uncertainty. To accommodate experiments in which investigators examine multiple outcomes or compare measurements against predefined reference values, we additionally developed a Reference & endpoint tests workflow within the MATLAB edition. This module allows researchers to define the family of endpoints to be examined, specify the treatment of missing observations, and perform adjustments for multiple comparisons using established procedures for controlling familywise error or the false discovery rate^16–18^.

Additional modules extend these capabilities to other forms of experimental data. RelationLab provides correlation and regression analyses with accompanying diagnostic plots, while CurveLab supports the fitting and visualization of experimental responses. Parameters obtained from individual experimental units through CurveLab can subsequently be incorporated into DesignLab analyses while preserving their association with the original measurements. OutcomeLab generates time-to-event analyses and survival curves with corresponding information concerning censoring, numbers at risk, and statistical comparisons. DistributionLab provides several approaches for examining the distribution of experimental measurements, including histograms, probability density plots, empirical cumulative distribution functions, and quantile-quantile plots. Expression workflows facilitate the visualization of gene expression data through group summaries, heatmaps, and volcano plots, while the 3D Lab enables researchers to examine multidimensional experimental responses using surface, contour, and three-dimensional scatter plots.

Across these workflows, we sought to preserve the distinction between the statistical quantities calculated during analysis and the graphical elements used to represent them. Measures of variability, confidence intervals, fitted responses, and descriptive distributions therefore retain their respective analytical meanings as researchers prepare their figures. Collectively, these modules provide a common environment for analyzing and visualizing a broad range of experimental data while preserving information relevant to the interpretation of the figures.

### LivePlot enables interactive figure preparation while preserving statistical results

Scientific figures frequently undergo considerable revision throughout the development of a study as researchers explore different representations of their data, communicate preliminary findings, and prepare figures for publication. To facilitate this iterative process, we developed LivePlot, an interactive figure-editing environment that allows researchers to modify the graphical presentation of their results without repeating the underlying statistical analysis (**Fig. 3a**).

**Figure 3.**
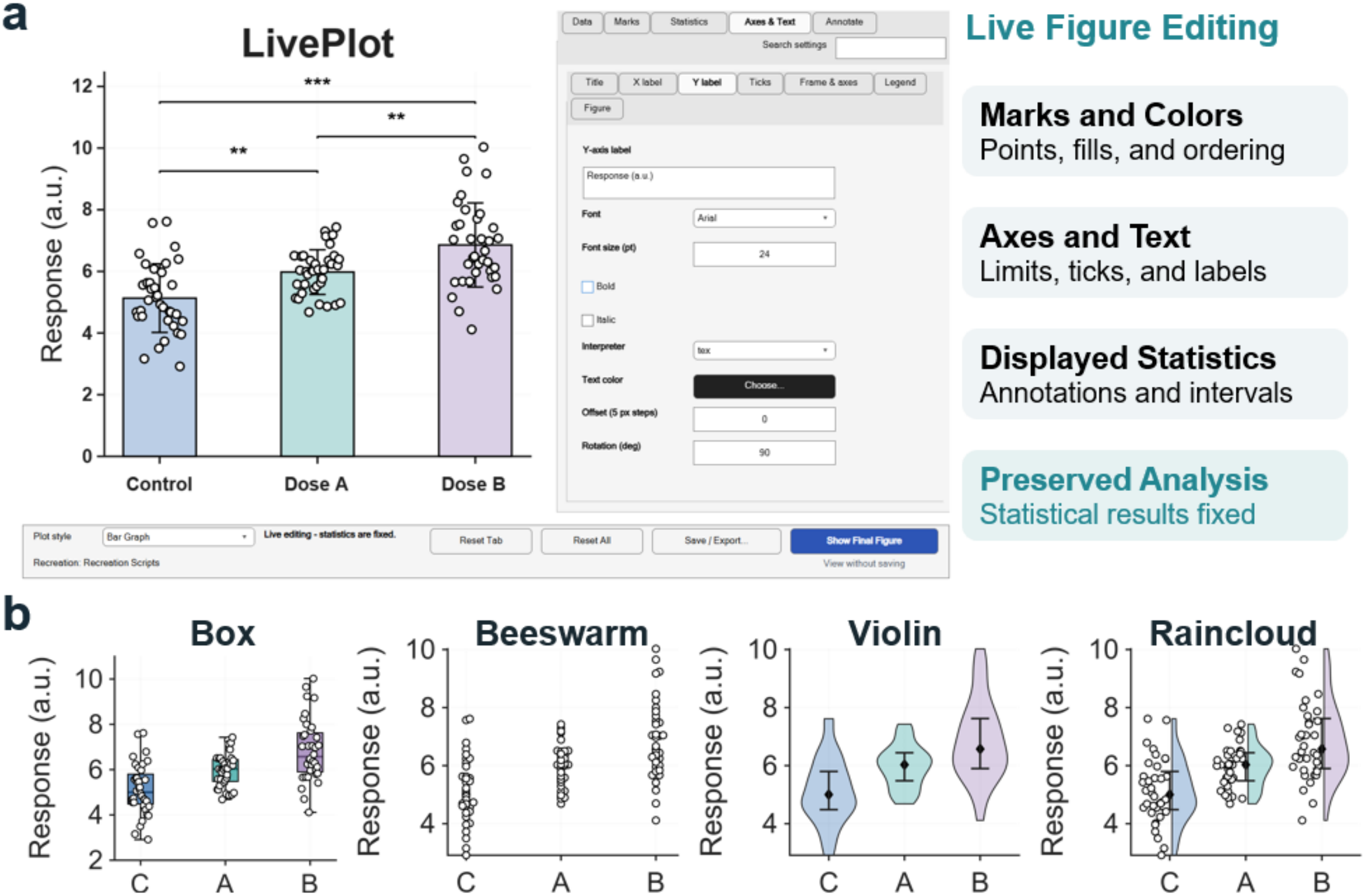
LivePlot separates interactive presentation editing from the saved statistical result. **a.** LivePlot combines a plotting canvas with controls for marks, colors, axes, text and the display of statistical annotations. Users revise the visible presentation while the saved statistical result remains fixed. **b.** Box, beeswarm, violin and raincloud displays illustrate complementary ways to present synthetic grouped observations.

LivePlot provides users with direct control over the appearance and organization of graphical elements, including colors, symbols, line properties, fill patterns, axis settings, text, legends, and statistical annotations. Changes to these properties are reflected in the graphical presentation, allowing researchers to examine the appearance of their figures throughout the editing process. Additional controls specific to individual plot types provide flexibility in the representation of experimental observations, measures of variability, fitted responses, reference bands, and statistical comparisons. Researchers can also save and reuse customized styling palettes to maintain visual consistency among figures prepared for the same study.

An important feature of LivePlot is the ability to modify how a statistical result is communicated without altering the result itself. For example, researchers examining differences among experimental groups can transition between box, beeswarm, violin, and raincloud plots to emphasize different characteristics of the underlying data (Fig. 3b). Similarly, individual statistical comparisons can be displayed or hidden according to the purpose of a figure while remaining part of the completed analytical result. Thus, changes to graphical presentation remain distinct from changes to the experimental observations, statistical methods, or comparisons used to obtain the result. When researchers modify the underlying analysis, FIRE creates a new analytical result rather than replacing the scientific information associated with an earlier presentation.

Upon completing the graphical presentation, users can examine the finalized figure, return to LivePlot for further modification, or export the figure in a variety of graphical and editable formats. Within Project Mode, users can additionally save these presentations as distinct figure revisions that remain associated with the analysis from which they were generated. This enables researchers to maintain several graphical representations of the same experimental findings and revisit earlier versions as a study progresses.

### MATLAB and Python implementations facilitate accessibility and independent figure recreation

FIRE Plotting Studio was initially developed within MATLAB to provide researchers with graphical access to its numerical, statistical, and visualization capabilities. To extend the accessibility of the application beyond the MATLAB environment, we subsequently developed a complementary Python implementation. Both editions provide graphical interfaces through which researchers can import data, perform analyses, customize scientific figures, and organize their work within research projects (**Fig. 4a**).

**Figure 4.**
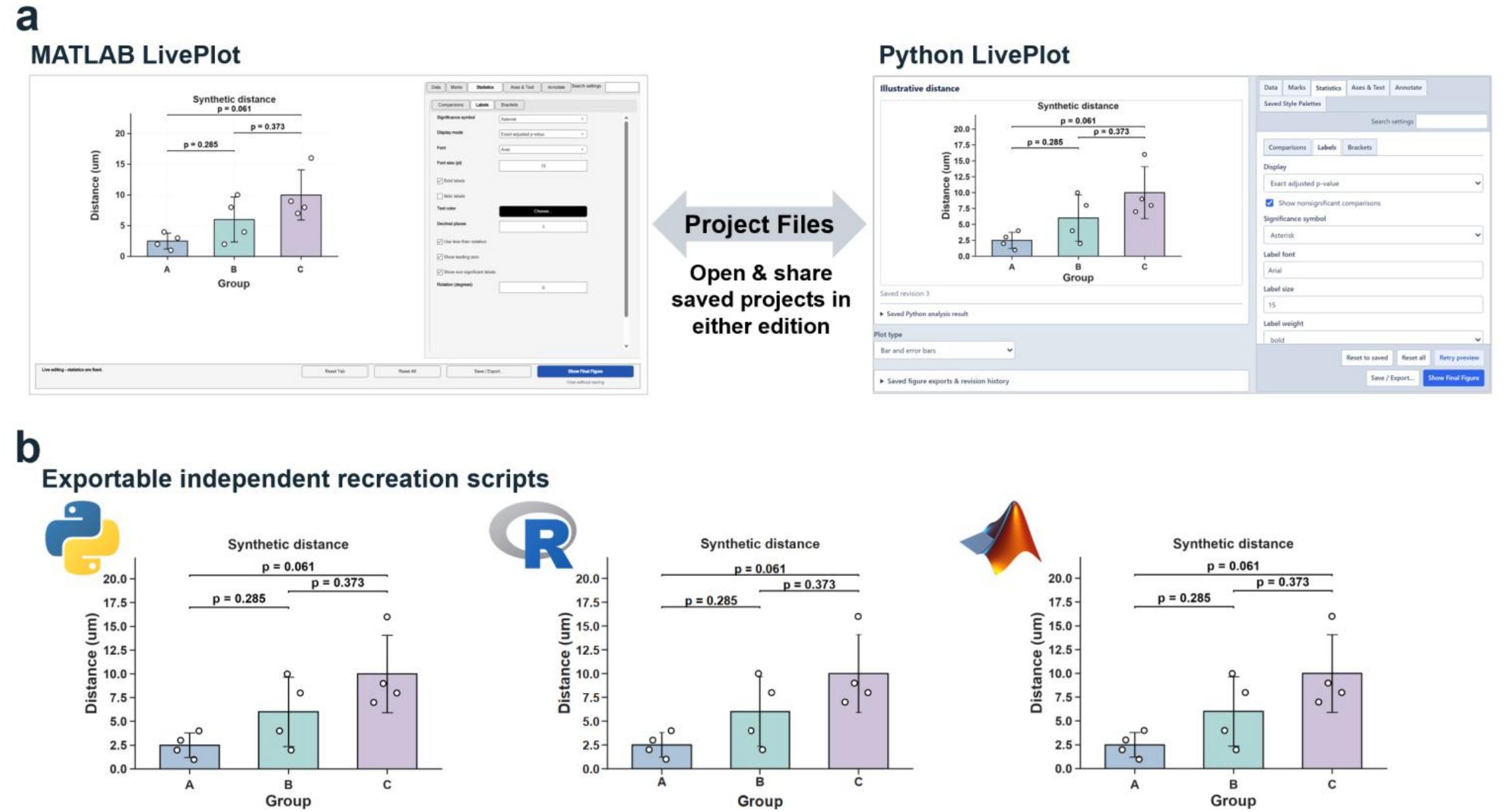
MATLAB and Python implementations provide complementary authoring environments and independent figure recreation across computational platforms. **a.** The MATLAB and Python editions of FIRE Plotting Studio provide interactive graphical interfaces for data analysis, figure preparation, and project management. A common synthetic group-comparison example illustrates the presentation of corresponding analytical results within both authoring environments. Portable project files facilitate the exchange of editable research projects between the two editions. **b.** Standalone recreation exports enable saved graphical presentations to be reconstructed independently of FIRE using Python (left), R (middle), and MATLAB (right). All quantitative examples use synthetic data. *Trademarked logos in (b) are used with permission*.

The Python edition operates through a local browser-based interface, providing an alternative authoring environment that does not require a MATLAB license. While this work provides researchers with alternative environments for figure preparation, we sought to enable the graphical outputs of FIRE to be reused independently of the application. To accomplish this, we implemented the generation of standalone figure recreation scripts in MATLAB, Python, and R. These scripts incorporate the numerical values and graphical properties associated with a saved figure, including the plotted observations, statistical summaries, applicable uncertainty intervals, annotations, and presentation settings. Upon execution, the scripts generate new graphical objects within their respective computational environments rather than displaying a previously exported image.

Using a synthetic group-comparison dataset, we illustrate the graphical presentation of experimental observations, group summaries, and statistical comparisons across the MATLAB and Python editions of FIRE and their corresponding recreation outputs (**Fig. 4b**). The standalone scripts preserve the plotted numerical values and statistical comparison labels while allowing researchers to further modify the resulting graphical objects within their preferred computational environment. This approach also allows collaborators to reuse a figure generated in MATLAB without requiring access to the original application or a MATLAB license.

The recreation of a graphical presentation is intentionally distinct from the recomputation of its statistical analysis. The recreation scripts use the results obtained from the completed analysis to reconstruct the selected figure, thereby preserving the analytical content communicated by the original presentation. Researchers seeking to independently evaluate or repeat the statistical analysis can instead examine the associated analytical information and exported data. Together, the MATLAB and Python implementations, standalone recreation scripts, and browser-based inspection capabilities provide complementary means of accessing scientific figures and their supporting information. Project-exchange adapters provide an additional pathway for transferring selected research records between the two authoring environments, as described in the Methods.

### Project Mode preserves experimental and analytical information throughout figure development

As experimental studies progress, researchers frequently accumulate multiple datasets, statistical analyses, and graphical presentations of their findings. Although these materials may originate from the same experiment, their relationships can become increasingly difficult to identify as individual files are modified or replaced. To address this problem, we developed Project Mode to organize experimental information, datasets, analytical results, and scientific figures as interconnected components of a research project (**Fig. 5a**).

**Figure 5.**
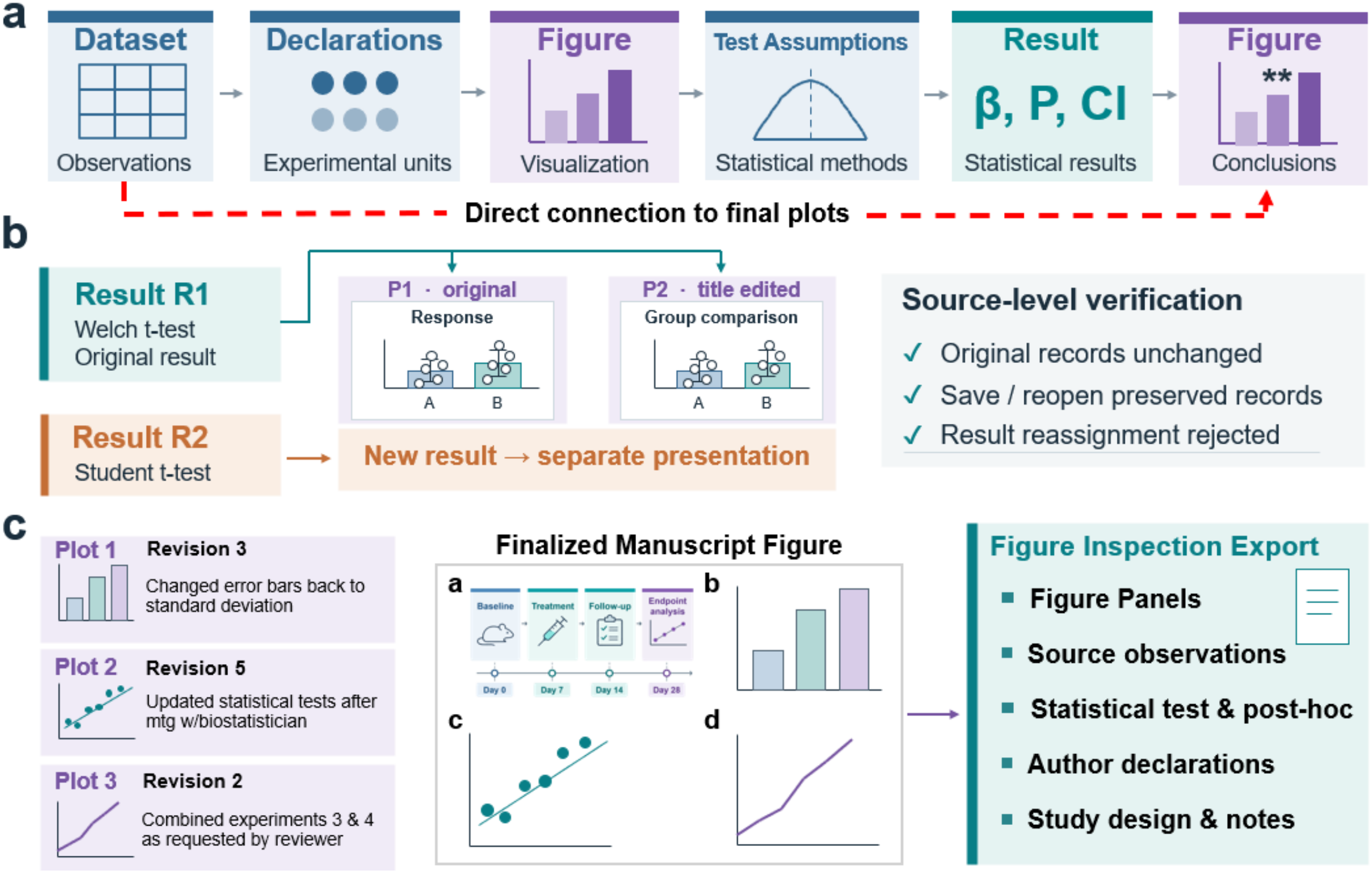
Project Mode preserves the connections among experimental data, statistical analyses, & figure revisions. **a.** Linked project records preserve the relationships among datasets, experimental designs, analysis plans, statistical results, and figure presentations. Descriptive plots can reference datasets directly (red dashed arrow). **b.** Verification using synthetic data demonstrates that figure revisions (P1 and P2) retain their association with the original analytical result (R1) following a new analysis (R2). Saving and reopening on a different computer using a different software preserved these records without additional statistical analyses. **c.** Selected figure revisions are associated with manuscript panels, enabling their supporting experimental and analytical information to be exported through Figure Inspection Packages. Panels **a** and **c** are explanatory schematics.

Within a project, researchers can organize related datasets, document experimental questions and design considerations, perform analyses, and save multiple graphical presentations of their findings. Rather than treating a saved figure as an independent graphical file, FIRE maintains an explicit association between the figure and the dataset or completed statistical analysis from which it was generated. Consequently, several graphical presentations can originate from the same analytical result, allowing researchers to prepare figures for different purposes without creating duplicate analyses. When an investigator subsequently performs a new analysis, the earlier figures retain their association with the results from which they were originally generated.

To examine the preservation of these relationships during figure revision and subsequent analysis, we evaluated the Project workflow using the Python beta 6.0 implementation (**Fig. 5b**). A synthetic dataset containing ten observations was initially analyzed using a Welch comparison, from which we generated a bar plot. We subsequently modified the title of the figure and saved the modified presentation as a new revision. A second analysis of the dataset using a Student comparison generated a separate analytical result. Both figure revisions maintained their association with the original Welch result, and the serialized content of the original result and presentation remained unchanged. Furthermore, saving and reopening the project preserved the serialized project content. To determine whether presentation editing or project reopening initiated additional statistical analyses, we monitored calls to the analytical engine throughout this process. The engine recorded two calls, corresponding to the two statistical analyses explicitly requested, and no additional calls during presentation saving or project reopening. The application also rejected an attempt to redirect the existing presentation history to the second analytical result. These findings demonstrate that researchers can preserve and revisit earlier graphical presentations without inadvertently replacing the statistical results associated with them.

We further extended Project Mode to facilitate the organization of scientific figures during manuscript preparation. Within the MATLAB edition, researchers can associate saved graphical presentations with their intended manuscript figure and panel designations (**Fig. 5c**). Each selected panel identifies the specific saved figure revision, allowing researchers to retain the exact presentation used in a manuscript even as additional analyses and figure revisions are developed within the same project. These selections also provide the basis for generating Figure Inspection Packages. By maintaining these relationships throughout the development of a study, Project Mode provides researchers with a means of returning to previously generated figures, examining their analytical origins, and continuing their work from saved research materials. The organization of these materials within a project also facilitates the transfer of work among laboratory members and collaborators, particularly when studies extend across multiple investigators or prolonged periods of development.

### Figure Inspection Packages extend access to experimental & analytical information beyond the application

While the preservation of experimental and analytical information within a research project facilitates the work of the investigators, an additional objective of this work was to make this information more readily accessible to individuals evaluating the resulting scientific figures. We therefore developed Figure Inspection Packages that allow researchers to export selected manuscript figures together with their associated experimental declarations, analytical results, and supporting data into a self-contained, interactive HTML environment (**Fig. 6a**). Recipients can open these packages directly through a web browser without installing FIRE, accessing the original research project, or establishing an internet connection. The inspection interface organizes the exported materials according to their manuscript figure and panel designations, allowing users to navigate among individual graphical presentations and examine the corresponding information. For each selected panel, the interface provides a summary of the plotted quantities, experimental structure, statistical methods, measures of uncertainty, and available analytical results. Users can examine more detailed information and download included datasets for further analysis within their preferred computational environment.

**Figure 6.**
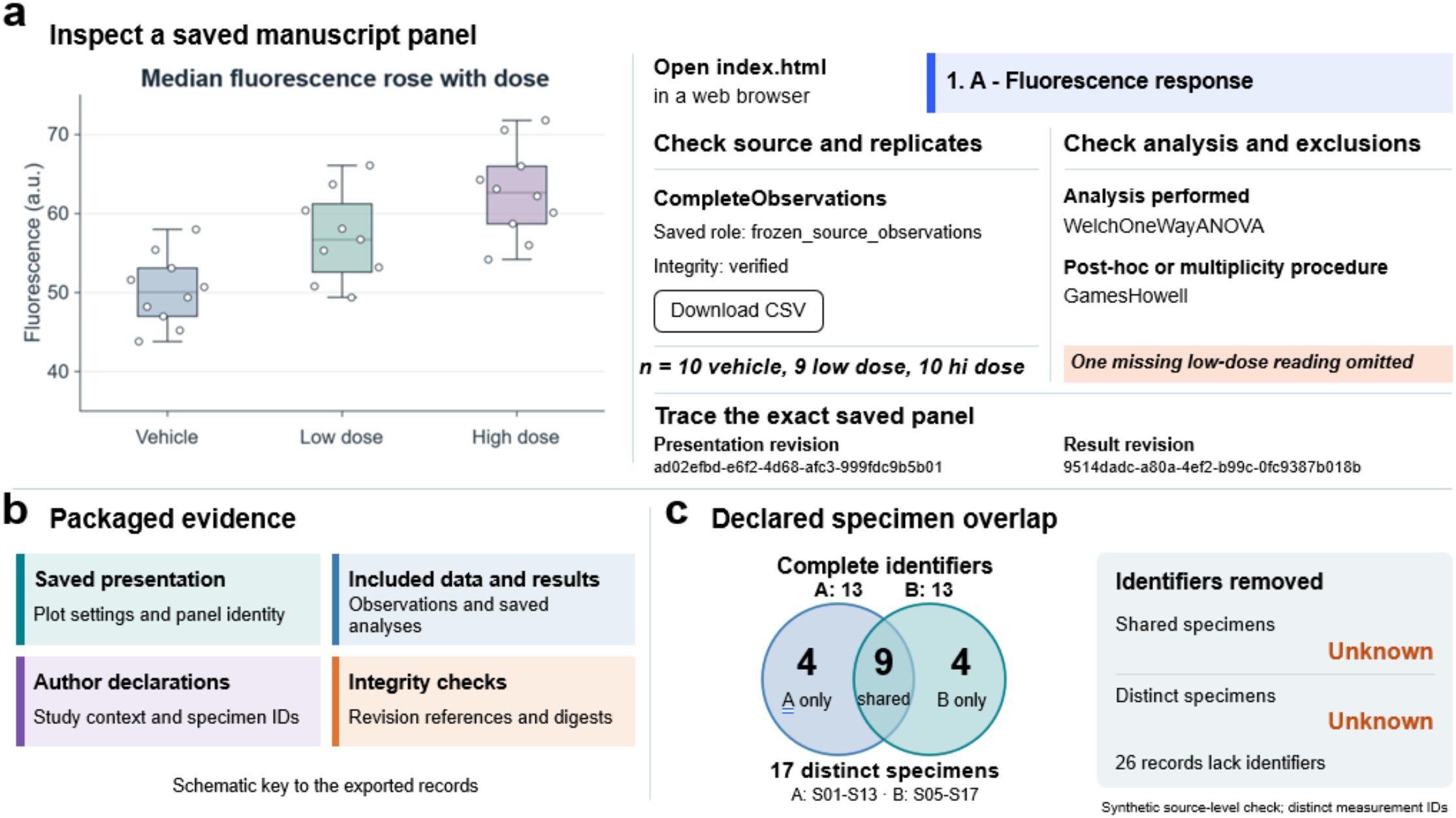
Figure Inspection Packages extend access to the evidence supporting scientific figures. **a.** Offline inspection of a saved panel showing synthetic fluorescence measurements, with access to source observations, statistical methods, exclusions, and revision identifiers. **b.** Categories of supporting information included in the exported package. **c.** Verification of specimen relationships across two synthetic panels, each containing 13 specimens, with nine shared and 17 distinct specimens overall. Removing specimen identifiers prevents determination of the exact overlap and distinct specimen counts. Set-diagram areas are schematic.

Of particular importance to the evaluation of this information is the ability to distinguish among information captured directly by the application, information declared by the investigator, and information that is unavailable or remains unresolved. To facilitate this distinction, we developed a reporting structure that identifies the origin and availability of individual elements of the figure’s supporting information (**Fig. 6b**). For example, when examining the fluorescence measurements illustrated in Fig. 6a, a reader can access the observations associated with the selected presentation, examine the statistical methods performed, identify the omission of a missing measurement, and trace the figure to the specific saved analytical result from which it was generated.

We additionally implemented the ability to examine relationships among specimens contributing to different figure panels. In biomedical research, multiple experimental outcomes are frequently obtained from the same biological specimens. However, the number of observations reported in individual panels does not necessarily indicate whether the measurements originated from the same or different specimens. To demonstrate the ability of FIRE to identify these relationships, we generated two synthetic panel records, each containing 13 observations (**Fig. 6c**). The first panel contained measurements associated with specimens S01-S13, while the second contained measurements associated with specimens S05-S17. Individual observations were assigned distinct measurement identifiers to distinguish separate measurements obtained from the same specimen. Although both panels contained the same number of observations, the application identified nine specimens common to both panels, four specimens unique to each panel, and 17 distinct specimens across the two panels. When the specimen identifiers were removed, the application retained the 26 observations but reported the number of shared and distinct specimens as unavailable. This demonstrates how Figure Inspection can expose relationships among experimental measurements that cannot be established from the plots or reported sample sizes alone.

During preparation of a Figure Inspection Package, researchers can select the figure revisions and supporting materials to be included in the export. Figure- and panel-specific links further enable authors to associate individual manuscript panels with their corresponding inspection materials. Consequently, a reader can move from a reported graphical result to its accompanying experimental and analytical information without requiring access to the investigator’s entire research workspace. Through the development of Figure Inspection Packages, we extended the information preserved during experimental analysis and figure preparation to the subsequent evaluation of scientific findings.

## Discussion

The development of FIRE Plotting Studio was motivated by a problem that extends beyond the generation of reproducible scientific figures: the preservation and accessibility of the information necessary to understand and evaluate the experimental findings they communicate. In the present work, we demonstrate how experimental design documentation, statistical analysis, and scientific figure preparation can be integrated within a common research environment, allowing the relationships among these activities to be preserved throughout the development of a study. Our initial motivation was to address challenges encountered within research laboratories by providing investigators, laboratory members, collaborators, and principal investigators with more readily accessible information concerning the experimental and analytical basis of individual scientific figures. However, as the platform developed, it became apparent that extending access to this information beyond the application itself could similarly benefit those involved in the evaluation and interpretation of published research, including peer reviewers and readers, as well as investigators and funding agencies evaluating preliminary scientific findings presented in research proposals. In this context, FIRE extends the utility of scientific figures beyond their conventional role as graphical representations of experimental findings, enabling them to serve as points of access to the evidence supporting those findings.

While there have been considerable efforts to establish guidelines for transparent and reproducible research, much of the responsibility for documenting, organizing, and communicating experimental and analytical information remains with the individual investigator^5–8^. Of particular importance is the additional time and effort required to maintain this information throughout a study, especially when these activities occur independently of the workflows researchers use to analyze their data and prepare their figures. One of the central objectives in the development of FIRE was therefore to reduce this burden by incorporating the preservation of information into activities that researchers already routinely perform. When investigators define experimental groups, identify experimental units, select statistical methods, or determine how their results should be represented, they are already establishing much of the information necessary for the subsequent interpretation of their findings. By capturing and retaining this information as these decisions are made, FIRE enables researchers to reuse it throughout figure development, collaboration, and manuscript preparation. Accordingly, rather than approaching transparent reporting primarily as a responsibility associated with publication, we sought to facilitate its incorporation into the everyday conduct of research.

The preservation of experimental structure is particularly important in biomedical research, where the relationship between individual measurements and independent experimental units can vary considerably among experiments. Multiple observations may originate from a single biological specimen, measurements may be repeated over time, and several experimental outcomes may be obtained from the same group of specimens. Failure to adequately account for or communicate these relationships can have important consequences for statistical inference and the interpretation of experimental findings^1^. Through the integration of experimental design declarations with data preparation, statistical analysis, and visualization, FIRE provides investigators with a common environment in which to examine these relationships. Furthermore, as demonstrated through our examination of specimen overlap across figure panels, identical reported sample sizes do not necessarily reflect the use of identical or entirely independent sets of specimens. Access to this information is particularly valuable when evaluating studies in which several experimental outcomes collectively support a biological conclusion. Making these relationships more accessible provides researchers with additional context through which to assess the extent and nature of the experimental evidence supporting such conclusions.

An additional consideration in the development of FIRE was the iterative nature of scientific research. As studies progress, researchers frequently revisit experimental findings, examine alternative analytical approaches, and modify how their results are presented. Consequently, several versions of a dataset, analysis, or scientific figure may coexist within a laboratory. By maintaining explicit relationships among datasets, completed analyses, and individual figure revisions, FIRE allows these materials to evolve without losing their association with one another. This distinction between analytical results and their graphical presentations is particularly valuable during manuscript development, when considerable modifications to the presentation of experimental findings may occur without corresponding changes to the underlying analysis. Beyond facilitating figure preparation, the preservation of these relationships has important implications for the continuity of research within laboratories. As students and research personnel transition between projects or leave an institution, the ability of subsequent investigators to understand and build upon their work depends in part on the accessibility and organization of the information they leave behind. Maintaining figures alongside the experimental and analytical information from which they were generated provides a practical means of preserving this knowledge and facilitating the transfer of research among investigators.

While these capabilities provide immediate utility to researchers during the development of a study, the Figure Inspection Packages extend their relevance to the broader scientific community. Conventional scientific publications rely heavily upon figures, figure legends, methods sections, and supplementary materials to communicate experimental findings. Although each serves an important purpose, identifying the specific information associated with an individual figure panel can require considerable effort. By organizing experimental declarations, analytical results, and supporting data according to their corresponding manuscript panels, FIRE provides a complementary approach to the presentation of scientific evidence. A reader examining a particular finding can directly access information concerning the observations, experimental structure, statistical methods, and analytical results associated with that finding. Furthermore, by distinguishing information captured by the application from information supplied by the investigator or information that remains unavailable, the inspection interface allows readers to better understand the basis upon which individual statements are made. The ability to access these materials through a conventional web browser, without requiring specialized software or an internet connection, is particularly important for facilitating their use across laboratories, institutions, and scientific disciplines. We envision that such approaches could contribute to the evolution of supplementary research materials from largely static repositories of information toward interactive resources that facilitate the independent examination and reuse of scientific findings.

FIRE builds upon a growing body of work aimed at improving the accessibility, reproducibility, and transparency of scientific analysis and figure preparation. Applications such as gramm, Instant Clue, MakeMyFigure, and PyFigures demonstrate the considerable advances that have been made in statistical visualization, interactive analysis, reproducible figure construction, and the organization of supporting research materials^9–12^. Similarly, ENCORE and Vitessce illustrate the value of organizing computational research and providing accessible interfaces through which scientific data can be examined by others^13,14^. Our work contributes to these efforts by emphasizing the preservation of relationships among the experimental structure declared by the investigator, the analytical methods performed, the results obtained, and the specific graphical presentations selected for scientific communication. Importantly, the adoption of such principles does not require researchers to abandon the specialized software upon which their work depends. Biomedical research will continue to rely upon a diverse ecosystem of applications for data acquisition, image processing, statistical analysis, and visualization. The development of complementary MATLAB and Python implementations, together with the ability to independently recreate scientific plots in MATLAB, Python, and R, provides multiple avenues through which researchers can incorporate FIRE into their existing workflows. We anticipate that continued interoperability among scientific software will be particularly important in facilitating the broader adoption of transparent and reproducible research practices.

The integration of experimental design, statistical analysis, and scientific visualization also presents opportunities for improving research training and mentorship. Developing an understanding of experimental design and statistical inference is an important component of scientific training, yet these concepts can become disconnected from the practical activities through which trainees analyze and communicate their findings. By providing an environment in which experimental units, factor relationships, statistical recommendations, analytical results, and graphical representations can be examined together, FIRE provides a means through which these concepts can be discussed in the context of an investigator’s own experimental data. Similarly, laboratory members and principal investigators can use the information associated with individual figures as a common basis for discussing analytical decisions and the interpretation of experimental findings. Such interactions provide opportunities to identify misunderstandings or incomplete documentation during the development of a study.

The present work establishes the functionality of this framework through representative analytical workflows and targeted software demonstrations. Future studies examining its use across biomedical research applications will provide opportunities to quantify its impact on figure preparation, documentation completeness, and the ability of investigators and reviewers to recover and interpret supporting information. Although FIRE facilitates the documentation and examination of experimental and analytical decisions, the appropriateness of those decisions and the quality of the underlying experimental data remain the responsibility of the investigator. Continued development will focus on expanding interoperability, analytical capabilities, and the accessibility of figure-associated information across scientific workflows. Future development will explore the integration of these principles into a broader ecosystem of scientific applications across additional research workflows.

With the continued advancement of artificial intelligence and its increasing utility in software development, we anticipate considerable growth in both the number and capabilities of applications available to the scientific community. We recognize that many of the capabilities presented in this work will continue to evolve, both through further development of FIRE Plotting Studio and through the efforts of other researchers and software developers. Our motivation was to broaden access to the application as well as provide a foundation upon which others can build, adapt, and improve upon these capabilities. As tools emerge for scientific analysis and visualization emerge, we hope that comparable efforts will be directed toward improving how these tools facilitate the preservation, accessibility, and communication of experimental and analytical information.

The purpose of FIRE Plotting Studio is to make transparent scientific reporting easier to achieve while enabling transparency and accountability in reporting. As such, we developed this application to enable scientific transparency as a natural outcome of conducting research, rather than an additional responsibility upon researchers at the time of publication. As the capabilities of scientific software continue to advance, achieving this objective will require consideration of not only what these tools enable researchers to accomplish, but also how their design facilitates the documentation and communication of their work. Through the integration of experimental design, statistical analysis, figure preparation, and independent inspection of supporting evidence, we demonstrate one approach toward achieving this objective. We hope that the principles underlying this work will extend beyond FIRE Plotting Studio and help inform the development of future scientific software.

## Methods

### Software development and implementation

FIRE Plotting Studio was developed as a graphical application in MATLAB and subsequently implemented as a complementary application in Python. The present work describes the beta 6.0 distributions of both applications. The MATLAB source implementation is internally designated version 6.0.0-beta.1 and was distributed in the beta v6.0.0 source archive. Its reference development and qualification environment was MATLAB R2026a Update 5 with Statistics and Machine Learning Toolbox. The Windows and Apple Silicon macOS distributions of the Python application contain package version 6.0.0.

The MATLAB implementation separates data preparation, statistical analysis, record validation, graphical interfaces, figure rendering, project management, and export into dedicated software components. MATLAB projects are stored in a validated MAT-v7.3 file structure with a “.plotproj” extension. The Python implementation provides corresponding analytical, visualization, and project-management capabilities through a locally hosted browser interface, with project information retained in a structured JSON-based format. The two implementations share a common organizational approach to experimental data, statistical results, and graphical presentations while employing the numerical and graphical capabilities of their respective computational environments. The Python implementation uses NumPy, SciPy, pandas, and Matplotlib for numerical computing, statistical analysis, data organization, and graphical rendering^19,20^. The application was structured to distinguish the scientific information associated with an experiment from the graphical properties used to communicate its results. This organizational principle underlies the design of the analytical modules, LivePlot, Project Mode, standalone recreation exports, and Figure Inspection Packages.

### Data import, variable mapping, and preservation of source information

Researchers can import experimental data from commonly used tabular file formats, including CSV and Excel spreadsheets, with additional support for delimited text and primitive MATLAB data arrays through designated import workflows. Manual data entry and bundled example datasets provide alternative means of supplying experimental data. Following import, users identify the variables required by the selected workflow, including response variables, experimental groups, factors, observation identifiers, and experimental-unit identifiers. The application examines the assigned variables and evaluates their compatibility with the intended analytical procedure before execution.

To facilitate the incorporation of existing research materials, we implemented import workflows for GraphPad Prism files. Within the MATLAB Project workflow, the application identifies the source data table, retains the original table and cell coordinates of imported observations, and records applicable exclusion flags. Observations marked for exclusion remain associated with their source dataset but are excluded from statistical analysis by default. Researchers review the imported table and variable assignments before incorporating the data into their project. Selected import workflows additionally accommodate compatible graphical descriptors or externally calculated analytical results, with the origin of these materials retained in the corresponding records. The application distinguishes externally supplied statistical results from results calculated within FIRE. For example, imported effect estimates and significance values used to construct volcano plots retain their assigned analytical meaning and source-column information. The generation of a graphical presentation from externally supplied results does not initiate a new statistical analysis.

During data preparation, FIRE distinguishes the original observations from the subset included in an analysis, the prepared values supplied to a statistical procedure, and the quantities subsequently represented in a figure. Missing observations, exclusions, incomplete pairs, and technical-replicate handling are addressed according to the requirements of the selected analytical workflow. Where multiple technical measurements are aggregated, the resulting analytical values retain their association with the contributing observations. This organization preserves the distinction between the number of measurements collected and the number of independent experimental units represented in an analysis.

### Experimental design and identification of experimental units

The Design Experiments module, implemented through DesignLab, allows researchers to describe the structure of an experiment by assigning response variables, observation identifiers, experimental-unit identifiers, and experimental factors. Factors are assigned according to their relationship with the experimental unit, including between-unit and within-unit factors. The application evaluates the internal consistency of the declared experimental structure before conducting the selected analysis. For example, assignments to between-unit factors must remain consistent within an individual experimental unit. When multiple observations occur within the same experimental-unit and condition combination, the researcher specifies how these measurements should be handled during data preparation. This includes the aggregation of technical replicates where appropriate. For paired experimental designs, observations are matched using experimental-unit and condition identifiers rather than their positions within a data table. The application identifies unmatched observations and retains information concerning the experimental units included in the resulting comparison. The direction of a paired contrast is recorded with the analytical result to preserve the interpretation of positive and negative effect estimates.

The design review examines the consistency of the information supplied by the investigator and its compatibility with the selected statistical procedure. Identification of the scientifically appropriate experimental unit and assignment of experimental relationships remain the responsibility of the investigator. Within Project Mode, researchers can additionally document experimental questions, hypotheses, measurements, and other relevant information alongside the corresponding datasets and analytical results.

### Statistical analysis and interpretation of uncertainty

FIRE provides dedicated analytical workflows for independent-group comparisons, paired experiments, factorial designs, longitudinal measurements, reference-value comparisons, multiple endpoints, gene expression, time-to-event data, curve fitting, correlation and regression, and descriptive distributions. The statistical methods and available follow-up procedures are determined by the selected analytical module and software edition.

Independent-group comparison workflows include Student’s and Welch’s t-tests, Wilcoxon rank-sum tests, ordinary and Welch’s one-way analyses of variance (ANOVA), Brown-Forsythe tests of group means, and Kruskal-Wallis tests, together with compatible post-hoc procedures. The application provides statistical recommendations based on the selected experimental structure, properties of the supplied data, and available diagnostic information. The resulting analytical record identifies the statistical method actually performed, the comparisons conducted, the significance level, and the applicable adjustment for multiple comparisons. Recommendations and configured analytical settings remain distinguishable from the methods executed.

The DesignLab workflows include paired t-tests, Wilcoxon signed-rank tests, fixed-effects factorial models, and repeated-measures and longitudinal analyses. For independent factorial designs involving unequal group variances, the MATLAB implementation additionally provides a statistical procedure based on the Welch-James formulation described by Johansen^21,22^. This implementation estimates the variance of each experimental cell separately and uses approximate F tests for factorial hypotheses and Welch-Satterthwaite degrees of freedom for individual contrasts. The unequal-variance factorial workflow accommodates complete independent-cell designs comprising one or two categorical factors. Each experimental cell requires at least two independent experimental units and a positive, finite sample variance. For two-factor designs, the model includes the interaction between factors, and main effects are evaluated using equally weighted cell means. The application calculates the covariance of the estimated cell means from the corresponding within-cell variances and sample sizes. Factorial hypotheses and planned contrasts are subsequently evaluated using this covariance structure. The procedure assumes independent observations and normal within-cell populations and generates a warning when individual cells contain fewer than five experimental units.

Repeated measurements, covariates, and random effects are handled separately from this analytical procedure. Longitudinal and repeated-design workflows incorporate the declared experimental-unit structure into the selected statistical model. The MATLAB random-intercept implementation accommodates one within-unit or time factor and up to one between-unit factor. The Python longitudinal random-intercept implementation uses asymptotic Wald-normal inference for fixed-effect tests and confidence intervals. The corresponding analytical records identify the methods used in each implementation.

### Reference-value comparisons and multiple-endpoint analyses

To accommodate experiments involving comparisons against predefined reference values or the evaluation of multiple experimental outcomes, we developed a dedicated Reference & endpoint tests workflow within the MATLAB edition. This workflow accommodates one-sample t-tests and Wilcoxon signed-rank tests against a specified reference value, Welch comparisons between independent groups, and paired t-tests between matched experimental conditions. Researchers identify the endpoints comprising the intended family of comparisons and specify how missing observations and incomplete experimental pairs should be handled.

Adjustments for multiple comparisons include the Holm and Bonferroni procedures for controlling the familywise error rate and the Benjamini-Hochberg and Benjamini-Yekutieli procedures for controlling the false discovery rate^16–18^. The Benjamini-Hochberg procedure assumes independence or appropriate positive dependence among tests, whereas the Benjamini-Yekutieli procedure accommodates arbitrary dependence among tests. To preserve the composition of a declared comparison family when an endpoint cannot be evaluated, the application provides an optional endpoint-reservation policy. Under this policy, unavailable endpoints are retained in the multiplicity calculation through an internal P-value placeholder of 1. The reported inferential quantities for these endpoints remain unavailable, thereby distinguishing an endpoint that could not be evaluated from an observed result that did not reach statistical significance.

Analytical results retain the applicable effect estimates, measures of uncertainty, test statistics, degrees of freedom, and raw and adjusted P values. Confidence intervals associated with individual estimates or contrasts are reported as pointwise intervals unless otherwise identified. Adjustment of P values for multiple comparisons does not alter the interpretation of these intervals.

### Additional analytical and visualization modules

*OutcomeLab* provides time-to-event analysis for independent subjects with right-censored observations. Its workflows include Kaplan-Meier estimation and accompanying information concerning censoring, numbers at risk, and statistical comparisons, including log-rank tests and designated group-based Cox proportional hazards analyses. *RelationLab* provides Pearson, Spearman, and Kendall correlation analyses, together with ordinary least-squares regression for a single predictor and accompanying regression diagnostics. Diagnostic plots retain their association with the corresponding fitted model and analytical quantities. *CurveLab* provides workflows for fitting and visualizing experimental responses. The analytical records retain the selected model, weighting procedure, experimental-replicate structure, fitted quantities, and available parameter estimates. Parameters calculated for individual experimental units can be incorporated into subsequent DesignLab analyses through designated workflows, preserving their association with the measurements from which they were obtained. *DistributionLab* provides descriptive representations of experimental data, including histograms, empirical cumulative distribution functions, kernel density estimates, and normal quantile-quantile plots. These representations allow investigators to examine the distribution of experimental observations independently of inferential comparisons. *ExpressionLab* workflows accommodate supplied gene expression measurements and analytical results, including group summaries, heatmaps, and volcano plots. The application retains the assigned measurement scale and the analytical meaning of supplied values. Raw-Ct normalization and general differential-expression pipelines constitute separate upstream analytical procedures.The *3D Lab* provides graphical representations of multidimensional experimental data through response surfaces, contours, and three-dimensional scatter plots. The corresponding records distinguish observed experimental summaries from interpolated values and model-derived predictions. For XYZ scatter plots, additional measurements or categorical variables can be assigned to the color of individual observations, allowing researchers to represent relationships such as experimental condition, time, cycle number, or measurement sequence within a three-dimensional graphical presentation.

### Interactive figure preparation and export

LivePlot was developed to provide an interactive environment for modifying scientific figures while preserving their association with the original dataset or completed statistical analysis. Each saved graphical presentation retains the information required to identify its scientific source together with the graphical properties used to represent the result. LivePlot provides controls for graphical elements, including symbols, colors, line properties, fill patterns, axis settings, text, legends, reference bands, and statistical annotations. Additional controls are available according to the graphical representation selected by the researcher. Statistical annotations are associated with the corresponding comparisons retained in the completed analytical result. Users can modify the appearance or visibility of these annotations without altering the underlying statistical analysis. Changes to the data included in an analysis, the selected statistical method, or the comparisons performed generate a new analytical result.

The application distinguishes figure preview, external file export, and the saving of an editable presentation within a research project. Users can examine the finalized appearance of a figure before returning to LivePlot for further modification or exporting the selected presentation. Export workflows provide raster and vector graphical formats, editable representations, numerical summaries, statistical reports, and standalone recreation scripts according to the requirements of the selected plot type.

Within Project Mode, saving a modified graphical presentation creates a new figure revision linked to its corresponding dataset or completed analytical result. Descriptive graphical presentations retain their association directly with the relevant dataset without requiring the generation of an inferential statistical result. Quick Plot workflows provide direct access to analysis and visualization, whereas the preservation of project-level figure history occurs through the corresponding Project workflows.

### Project organization and preservation of figure revisions

The Project data structure organizes datasets, experimental declarations, analysis specifications, completed analytical results, and graphical presentations as distinct but interconnected components. Individual components retain identifying information and references to their associated records, allowing the application to recover the scientific information used to generate a particular figure. When researchers modify the graphical presentation of a saved figure, the application records the modified presentation as a new revision within the corresponding figure history. Each revision retains its association with the dataset or analytical result from which it was generated. Subsequent statistical analyses generate separate analytical results that coexist with the earlier results and graphical presentations. Content digests identify designated serialized records and support verification of their consistency. The Python implementation uses deterministic JSON serialization and SHA-256 digests for designated project records. Project management additionally incorporates dependency checks during record removal and edition-specific mechanisms for saving projects, generating separate project copies, recovering saved materials, and managing access to project files.

To facilitate manuscript preparation, the MATLAB implementation provides a workflow for organizing saved graphical presentations according to their intended manuscript figure and panel designations. Researchers assign panel labels and determine the order of individual graphical presentations. Each panel designation identifies a specific saved presentation revision rather than automatically selecting the most recent revision of a figure. These arrangements retain the identity of the graphical presentations selected for a manuscript and provide the corresponding selections for generating Figure Inspection Packages. The manuscript arrangement workflow preserves the relationships among individual figure components and their supporting information. Researchers can assemble the final graphical layout of a multipanel figure within their preferred figure-assembly software.

### Standalone figure recreation

Standalone recreation workflows were developed to enable scientific figures prepared within FIRE to be reconstructed independently of the authoring application. These workflows generate executable scripts and associated graphical information for MATLAB, Python, and R. Recreation exports from the MATLAB edition retain the numerical and graphical information required to reconstruct the selected presentation, including plotted observations, calculated summaries, curve coordinates, uncertainty intervals, annotations, labels, legends, and graphical properties. The Python edition provides a native Python recreation package containing the selected project records and the renderer code needed to reconstruct the presentation, together with an R captured-state recreation workflow.

Upon execution, the exported scripts construct graphical objects using the numerical values and presentation information associated with the original figure. Descriptive recreation workflows can additionally reconstruct graphical quantities from the retained dataset. These procedures remain distinct from the execution of a new statistical analysis and do not repeat hypothesis tests or refit previously estimated statistical models.

Recreation capabilities are organized according to the graphical properties and plot families accommodated by each rendering environment. Three-dimensional recreation includes designated response-surface and XYZ scatter presentations, including categorical and continuous color mappings. The R implementation uses a captured fixed projection for three-dimensional scatter and supports linear, unlit orthographic response surfaces and corresponding contours.

The exported packages identify their applicable computational environments, software dependencies, and instructions for execution. Numerical values and saved analytical annotations retain their original meaning across recreation environments, while graphical appearance can vary according to the rendering device, font metrics, and graphical implementation of the recipient’s software.

### Project exchange between MATLAB and Python

To address the concerns over projects being restricted to only one software platform (MATLAB or Python), we developed a way to enable project files and folders to be shared and worked on collaboratively between MATLAB and Python. The project exchange feature is separate from standalone figure recreation and instead provides users the ability to export and share entire projects for continued use in the other platform. In either edition, “Share Editable Copy” writes a single portable project file (.fireportable.json) containing the records needed to continue supported workflows. The recipient opens this file with Open Project in the other edition and continues in its standard project workspace without requiring the sending application. Users can revise data, run a new analysis, and add or restyle figures while retaining the original records and the links between saved figures and their results. Opening a project or restyling a figure does not rerun the analysis unless selected. Native working files remain edition-specific wherein collaborators share a new editable copy to return changes. We verified this feature using round-trip tests and verified two-group Welch and two-condition paired t workflows.

### Offline Figure Inspection Packages

Figure Inspection Packages were developed to provide access to the experimental and analytical information associated with selected scientific figures independently of the original authoring application. The export workflow assembles selected graphical presentations, their associated analytical information, experimental declarations, and designated supporting data into a self-contained package. The package includes a versioned manifest, figure images, structured evidence records, and the HTML, JavaScript, and other resources required to present these materials in a local web browser.

The inspection interface operates without a remote server or internet connection. Recipients navigate among manuscript figures and panels and examine the information associated with each selected graphical presentation. The available records include experimental-unit information, observation counts, data inclusion and exclusion, analytical methods, numerical results, statistical comparisons, measures of uncertainty, and the meaning of individual graphical quantities. Authors can also include downloadable datasets and other supporting materials. The reporting structure distinguishes information captured by the application, information declared by the researcher, and information that is unavailable or remains unresolved. Statistical methods and adjustments are reported from compatible completed analytical records rather than inferred from the availability of analytical options. Observation counts, independent experimental-unit counts, and plotted summaries retain their respective meanings within the inspection interface.

Manifest references, presentation identifiers, and content digests support consistency checks between the selected graphical presentations and their associated information. Figure-specific and panel-specific destinations allow researchers to associate individual manuscript components with their corresponding inspection materials. For offline manuscript links, the designated HTML entry files remain alongside the extracted package. The opening of these links from Word or PDF documents is determined by the corresponding document reader and browser environment. Before distributing a Figure Inspection Package, researchers review the selected presentations, displayed identifiers, supporting information, and optional data downloads. This process enables authors to distribute materials relevant to individual manuscript figures without providing access to their entire research project.

### Specimen relationships and associated experimental evidence

To extend the information available through Figure Inspection, we implemented procedures for documenting and examining relationships among specimens, observations, and selected figure panels. Specimen evidence is established through explicit mappings between observations and their corresponding study context, specimen level, and specimen identifiers. The application uses these mappings to determine relationships among the specimens represented in individual figure panels. Observation identifiers are retained separately to distinguish repeated measurements obtained from the same specimen from repeated use of an individual measurement. The number of shared specimens is calculated from the intersection of the identified specimen sets, while the total number of distinct specimens represented across panels is calculated from their union. When specimen identities are unavailable, the application reports the corresponding relationship as unresolved rather than assuming that the observations originate from different specimens.

The evidence workflow additionally accommodates explicitly documented associations among specimens, source images, regions of interest, and derived quantitative measurements. These associations are established through supplied linkage records and presented alongside the corresponding graphical and analytical information. Designated evidence exports generate a retained version of the selected evidence record, accompanying disclosure text, a source-data workbook, and an interactive HTML presentation. Public-facing specimen identifiers can be separated from private identity crosswalks through the corresponding export workflow.

### Verification of analytical-result preservation during figure revision

To evaluate the preservation of relationships among completed analytical results, graphical presentations, and saved projects, we performed a targeted verification using the project and analysis interfaces of the Python beta 6.0 implementation. The application source was obtained from the distributed Python 6.0 wheel and executed using Python 3.12.16, NumPy 2.3.5, SciPy 1.17.0, pandas 2.2.3, and Matplotlib 3.10.8. Graphical rendering was performed using the non-interactive Agg backend of Matplotlib. This procedure evaluated the underlying application interfaces independently of the packaged graphical user interface. A synthetic dataset comprised five observations per experimental group. Group A contained values of 1, 2, 4, 5, and 7, and Group B contained values of 2, 4, 5, 7, and 9. The dataset was incorporated into a newly created research project and analyzed using an independent two-sample Welch’s t-test at a significance level of α = 0.05, without a post-hoc procedure or adjustment for multiple comparisons.

A bar plot containing individual observations and standard deviation error bars was generated from the completed analytical result. The title of the graphical presentation was subsequently modified, and the modified presentation was saved as a new revision within the corresponding figure history. A second statistical analysis of the same dataset was then performed using an independent two-sample Student’s t-test. The serialized representations of the original analytical result and graphical presentation were compared before and after the generation of the second analytical result. References associated with both graphical presentations were examined to determine whether they retained their association with the original Welch’s t-test result. The research project was subsequently saved to disk, reopened, and compared with its serialized representation before saving. Calls to the analytical engine were monitored throughout the procedure to distinguish explicitly requested statistical analyses from operations associated with figure editing, presentation saving, and project reopening.

### Verification of specimen relationships across figure panels

To evaluate the ability of FIRE to identify specimen relationships across individual figure panels, we generated two synthetic panel records, each comprising 13 observations associated with distinct specimens within the panel. Observations in panel A were assigned identifiers A01-A13 and associated with specimens S01-S13. Observations in panel B were assigned separate measurement identifiers and associated with specimens S05-S17. All observations were assigned to the same declared study context and specimen level, with specimen mappings identified as author declarations.

The specimen-coverage and overlap functions of the Python implementation were executed using these records. The resulting counts were compared with the expected intersection and union of the supplied specimen sets, comprising nine shared specimens, four specimens unique to each panel, and 17 distinct specimens across the two panels. Distinct measurement identifiers were used across the panels to evaluate whether shared specimens remained distinguishable from repeated use of the same measurement. The procedure was subsequently repeated following removal of the specimen identifiers from both panel records. Verification criteria included the preservation of all 26 observations, identification of the incomplete specimen information, and reporting of the exact shared and distinct specimen counts as unavailable.

### Use of artificial intelligence

Artificial intelligence tools, including ChatGPT and OpenAI Codex, were used to assist with software design, code development, debugging, documentation, development of software tests, literature retrieval, manuscript revision, and figure preparation. The authors retain responsibility for the design and implementation of the application, review of the generated code, interpretation of the analytical results, verification of the references, and accuracy of the scientific claims presented in this work.

### Data availability

The datasets used to illustrate the analytical and visualization workflows in this work comprise synthetic experimental data. Representative example datasets are included within the FIRE Plotting Studio distributions. The numerical values and specimen identifiers used in the targeted verification procedures are provided in the Methods. A permanent public archive containing the article-associated example datasets and verification materials will be linked upon release.

### Code availability

FIRE Plotting Studio is implemented in MATLAB and Python. Beta builds are currently available to invited testers at the University of Pittsburgh. The source code and public release packages are not yet publicly available, pending completion of a licensing review by the University of Pittsburgh’s Office of Innovation and Entrepreneurship. Third-party software components retain their respective licenses. The MATLAB edition requires MATLAB and the relevant toolboxes, while standalone figure recreation requires the specified computational environments and dependencies. A public repository and permanent software archive will be linked upon release of the version described in this work pending approval from the University of Pittsburgh.

## Acknowledgements

This work was supported by the National Heart, Lung, and Blood Institute of the National Institutes of Health under awards K99HL183755 to D.R.M. and R01HL157017 to J.P.V. The content is solely the responsibility of the authors and does not necessarily represent the official views of the National Institutes of Health.

## Author contributions

D.R.M. conceived and developed FIRE Plotting Studio, curated data, performed analyses and validation, and wrote the manuscript. T.M. performed analyses and validation, contributed to the application layout and user interfaces, data curation, methodology, and manuscript review and editing. A.P., C.C., J.A. and L.X.M. contributed to data curation, methodology, validation and manuscript review and editing. J.P.V. contributed to conceptualization, project administration, resources, software, supervision, funding acquisition and writing.

## Copyright and use of trademark logos

The MATLAB logo (the L-shaped membrane) in figure 4 panel b is a registered trademark of The MathWorks, Inc. and is reproduced with permission. It identifies the software used to recreate the corresponding plot and does not imply sponsorship or endorsement of FIRE Plotting Studio by MathWorks. The Python logo is a trademark of the Python Software Foundation and is reproduced in accordance with its trademark usage policy. The R logo is © 2016 The R Foundation and is reproduced under the Creative Commons Attribution-ShareAlike 4.0 International license Their use do not imply affiliation, sponsorship, or endorsement of FIRE Plotting Studio by their respective organizations.

## References

1. Lazic, S. E., Clarke-Williams, C. J. & Munafò, M. R. What exactly is ‘N’ in cell culture and animal experiments? PLoS Biol. 16, e2005282 (2018). 10.1371/journal.pbio.2005282

2. Weissgerber, T. L., Milic, N. M., Winham, S. J. & Garovic, V. D. Beyond bar and line graphs: time for a new data presentation paradigm. PLoS Biol. 13, e1002128 (2015). 10.1371/journal.pbio.1002128

3. Gosselin, R.-D. Insufficient transparency of statistical reporting in preclinical research: a scoping review. Sci. Rep. 11, 3335 (2021). 10.1038/s41598-021-83006-5

4. Errington, T. M., Denis, A., Perfito, N., Iorns, E. & Nosek, B. A. Challenges for assessing replicability in preclinical cancer biology. eLife 10, e67995 (2021). 10.7554/eLife.67995

5. Percie du Sert, N., et al. The ARRIVE guidelines 2.0: updated guidelines for reporting animal research. PLoS Biol. 18, e3000410 (2020). 10.1371/journal.pbio.3000410

6. Macleod, M., et al. The MDAR (Materials Design Analysis Reporting) Framework for transparent reporting in the life sciences. Proc. Natl Acad. Sci. USA 118, e2103238118 (2021). 10.1073/pnas.2103238118

7. National Academies of Sciences, Engineering, and Medicine. Reproducibility and Replicability in Science (The National Academies Press, 2019). 10.17226/25303

8. Sandve, G. K., Nekrutenko, A., Taylor, J. & Hovig, E. Ten simple rules for reproducible computational research. PLoS Comput. Biol. 9, e1003285 (2013). 10.1371/journal.pcbi.1003285

9. Morel, P. Gramm: grammar of graphics plotting in Matlab. J. Open Source Softw. 3, 568 (2018). 10.21105/joss.00568

10. Nolte, H., MacVicar, T. D., Tellkamp, F. & Krüger, M. Instant Clue: a software suite for interactive data visualization and analysis. Sci. Rep. 8, 12648 (2018). 10.1038/s41598-018-31154-6

11. Poudel, S., Shrestha, H. K., Crawford, J. C., Demontis, F. & Green, D. R. MakeMyFigure: an interactive platform for reproducible quantitative data visualization, analysis, and scientific figure construction. Preprint at bioRxiv 10.64898/2026.09.15.751916 (2026).

12. Aigouy, B. & Prud’homme, B. PyFigures: automated assembly of reproducible scientific figures, through an interface or a language model. Preprint at Preprints.org https://www.preprints.org/manuscript/202612.0017 (2026).

13. van Kampen, A. H. C. et al. ENCORE: a practical implementation to improve reproducibility and transparency of computational research. Nat. Commun. 15, 8117 (2024). 10.1038/s41467-024-52446-8

14. Keller, M. S. et al. Vitessce: integrative visualization of multimodal and spatially resolved single-cell data. Nat. Methods 22, 63–67 (2025). 10.1038/s41592-024-02436-x

15. Linsenmeier, R. A. Required computer science education in BME undergraduate programs. In 2020 ASEE Virtual Annual Conference Content Access (American Society for Engineering Education, 2020). 10.18260/1-2--35147

16. Holm, S. A simple sequentially rejective multiple test procedure. Scand. J. Stat. 6, 65–70 (1979). https://www.jstor.org/stable/4615733

17. Benjamini, Y. & Hochberg, Y. Controlling the false discovery rate: a practical and powerful approach to multiple testing. J. R. Stat. Soc. B 57, 289–300 (1995). 10.1111/j.2517-6161.1995.tb02031.x

18. Benjamini, Y. & Yekutieli, D. The control of the false discovery rate in multiple testing under dependency. Ann. Stat. 29, 1165–1188 (2001). 10.1214/aos/1013699998

19. Virtanen, P. et al. SciPy 1.0: fundamental algorithms for scientific computing in Python. Nat. Methods 17, 261–272 (2020). 10.1038/s41592-019-0686-2

20. Hunter, J. D. Matplotlib: a 2D graphics environment. Comput. Sci. Eng. 9, 90–95 (2007). 10.1109/MCSE.2007.55

21. Johansen, S. The Welch-James approximation to the distribution of the residual sum of squares in a weighted linear regression. Biometrika 67, 85–92 (1980). 10.1093/biomet/67.1.85

22. Villacorta, P. J. The welchADF package for robust hypothesis testing in unbalanced multivariate mixed models with heteroscedastic and non-normal data. R J. 9, 309–328 (2017). 10.32614/RJ-2017-049

